# Influence of Post Application Duration and Rates on Diazinon Dissipation and Residue Levels in *Brassica oleracea* Var*. Acephala* of Kimira-Oluch Smallholder Farmers Improvement Project, Kenya

**DOI:** 10.64898/2026.12.01.770654

**Authors:** George Odoyo Oromo, Philip Okinda Owuor, Bowa Kwach, Peter Otieno

## Abstract

Diazinon is widely used on *kale* in Kenya, often resulting in residues exceeding Codex maximum residue limits (MRLs, 0.05 mg/kg). This study investigated effects of post-application duration and application rates on diazinon dissipation in *kale*. A split-plot field trial evaluated five rates (0.00 to 2.50 L/ha) across eight harvesting intervals (0 to 21 days). Residues were quantified using QuEChERS extraction and LC-ESI-MS/MS. Residual levels decreased significantly with time but increased proportionally with application rates. At the recommended rate (1.25 L/ha), residues exceeded the MRL at the labeled 12-day pre-harvest interval (PHI), requiring a revised PHI of 14 days. Conversely, a half-rate (0.6125 L/ha) met the MRL within 12 days. These findings indicate that the current label PHI is inadequate for standard application rates in the study area, posing dietary exposure risks. We recommend extending the PHI to 14 days and adopting integrated pest management (IPM) techniques to ensure food and environmental safety.

## Introduction

Synthetic pesticides enhance crop production by reducing losses due to pests and diseases [1, 2]. Emerging environmental impacts of climate change, increasing populations, and diminishing arable lands have led to increased pesticide applications and unregulated occurrence in ecological matrices [3]. While most of the pesticides have been effective in the control of pests and diseases, inappropriate applications often raise public health concerns, especially ecological sustainability and food safety [4]. Pesticides are formulated with varying capacities for persistence, volatility and drift to impart repulsive and toxic effects on target organisms. As a result, pesticide residues have become globally ubiquitous in the environmental matrices, including foodstuffs [5]. The residues are exposed to non-target organisms mainly through ingestion of contaminated foods and contact, posing serious to lethal health hazards [6].

Use of pesticides in vegetable farming is widespread. Subsequently, recurrent pesticide residue monitoring studies in different parts of the world report residue findings in most vegetables, and often at levels above tolerable Codex maximum residue levels (MRLs)[7]. Vegetables are widely consumed and likely to be source of pesticides residues [8]. Residue levels are dependent on pesticide physicochemical properties, application conditions, and vegetable plant characteristics. Since pesticide dissipation rates and molecular degradation pathways are heavily modulated by local climatic conditions, crop surface characteristics, and application practices, generalized label pre-harvest intervals (PHIs) may not accurately reflect residue decay in specific agro-ecological zones [9]. For this reason, dissipation and persistence studies for specific pesticides and vegetable species should be carried out regularly.

*Brassica oleracea var. acephala* (*kale*) is a cruciferous vegetable belonging to the genus *Brassica*, species *Brassica oleracea*, group *acephala* [10, 11]. *Kale* has been an important food crop since about 2000 BC [12]. Among the cultivated exotic vegetables, *kale* is more climate change resilient [11] and is enriched with polyphenolic flavonoid compounds that minimize the risk of degenerative diseases including cancer [11, 13]. This makes the vegetable popular with farmers and consumers [11]. Indeed, it has played important role in the nutrition transition in Sub-Saharan Africa [14]. *Kale* cultivation involves application of various types and formulations of pesticides for the management of pests, including aphids, diamondback moths, fruit flies and worms, grasshoppers and locusts, red spider mites, and thrips [15]. The pests attack the roots and foliage and are carriers of diseases that lower quality and yield. Consequently, multiple pesticides have been registered for use in *kale* production. Diazinon (*O,O*–diethyl–*O*-(2-isopropyl-6-methyl-4-pyrimidinyl) phosphorothioate) (Figure 1) is one of the popular, accessible and affordable broad-spectrum organophosphate contact pesticides registered in Kenya for use in *kale* production [16, 17]. Diazinon was first registered in the U.S. in 1956 [18] and is currently sold under a variety of brand names as a pure substance or mixed with other products.

**Figure 1:**
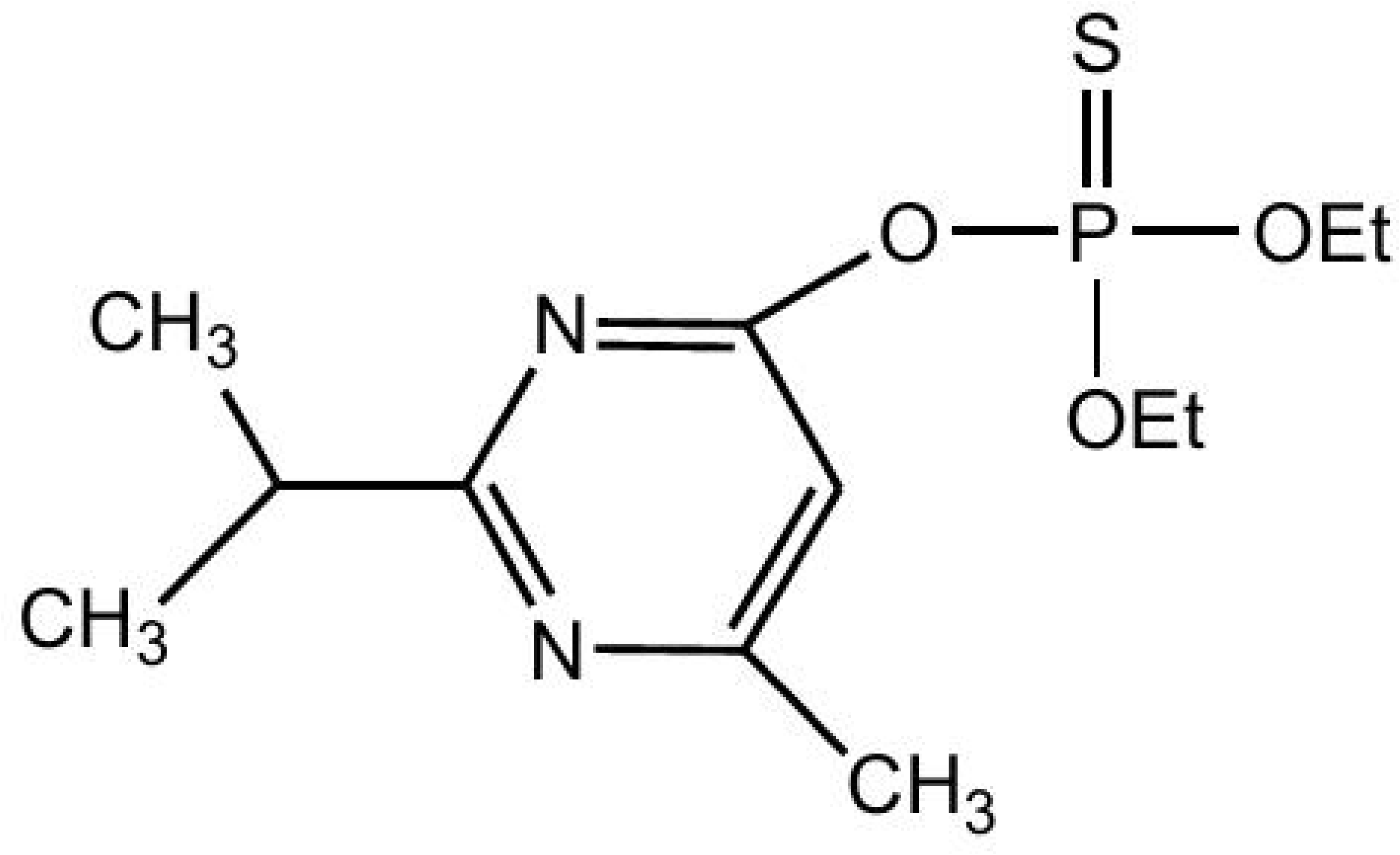
Molecular structure of di

Diazinon readily partitions to organic matter, readily vaporizes, and can persist in the environment for long before complete degradation, respectively [19]. The mechanism of diazinon action on target pests is based on its *in vivo* transformation into its oxon forms (diazoxon and hydroxydiazoxon), which inhibit the acetylcholinesterase enzyme (AChE) in insect pests with no hydrolytic activity [20]. The inhibition causes a rapid build-up of acetylcholine (ACh), over stimulating the nervous system and ultimately paralyzing and killing the pests[21]. Diazinon registration application conditions for *kale* production specify a rate of 1.25 litres/ha with a pre-harvest interval (PHI) of 12 days [17]. While diazinon could be a substitute for other potent but banned organochlorines, its use in crop production has controversies built around its adverse effects on human health[22]: effects which may increase with unregulated use in the environment [23]. Based on GAPs, at PHI of 12 days, diazinon applied at a rate of 12.5 mL/ha is expected to undergo dissipation that may reduce residual diazinon to levels below the Codex MRL of 0.05 mg/kg [17]. Due to changing environmental conditions, malpractices in the use of pesticides and *kale*-specific physiological and phenological characteristics, the persistence of diazinon residues in the *kale* vegetable may not be constant through decades, especially under different environmental conditions. However, there is limited data on how post-application durations and application rates affect the dissipation and diazinon residues in *kale*.

Kimira-Oluch Smallholder Farmers Improvement Project (KOSFIP) is an irrigation project located in Homa Bay County in the Republic of Kenya. The area is characterized by hot and humid climatic conditions with scanty rainfall of high variability in duration and amounts [24, 25]. High relative humidity of the location is due to close proximity to Lake Victoria and the irrigation water channels of the project. These conditions promote rapid spread of vegetable insect pests and diseases [26, 27], which the smallholder farmers manage by use of synthetic pesticides. While the label recommendations based on GAPs could be adequate for tolerable residual levels, compliance by smallholder farmers is often dismal [28]. Diazinon is widely used by the smallholder farmers of *kale* at KOSFIP. A recent baseline farm-gate survey by our team established that 78% of *kale* samples at KOSFIP had detectable diazinon levels, with 70% exceeding the Codex MRL [29]. However, that cross-sectional survey did not evaluate the kinetic dissipation of the pesticide under controlled experimental conditions.

Pesticide dissipation rates and half-lives vary across plant species and phenological stages [30, 31], as well as physicochemical properties of pesticides and environmental conditions [32]. The variations determine the setting of label pre-harvest intervals (PHI) and MRLs [33]. Dissipation over a post-application period (PAP) may be due to physical, chemical and microbial degradation [34, 35] and growth dilution [36]. In addition, volatilization from plant surfaces [37] and degradation through hydrolysis processes are influenced by multiple environmental factors, including temperature and humidity [38]. While global warming and climate change impacts have required genomic studies on *kale* to ensure climate resilience, enhanced nutritional values and productivity [39], the impact of such improvements on pesticide dissipation has not been evaluated. It has not been determined if the recommended PHIs are suitable for *kale* produced at KOSFIP and how different rates of application may influence the MRI levels.

Similar studies in diverse geographical locations reported pesticide residues, including diazinon at unacceptable levels in different types of vegetables and agro-ecological regions [29, 40–44]. Since pesticide residue levels in fruits and vegetables primarily obey the rate of application proportionality principle [45, 46], one of the suspect malpractices that may be associated with inappropriate residue levels has been disregard of the label rate of application [28, 47]. The disregard may occur when farmers perceive that the levels of insect infestation are high [28, 48]. The 12-day PHI may therefore be inappropriate for higher doses.

The current manuscript represents a completely novel, controlled kinetic field trial with no overlapping data, significantly expanding upon both the foundational farm-gate survey [29],, and the broader MSc thesis from which this work was developed [49]. The effects of post application harvesting durations and influence of rate of application of diazinon on its dissipation and residual levels in *kale* of the KOSFIP area at different rates of application are reported herein.

## Materials and Methods

### Safety Information

Diazinon (Diazol 60EC) is a toxic organophosphate insecticide that inhibits acetylcholinesterase. All field applications and laboratory extractions were conducted in well-ventilated areas using appropriate personal protective equipment (PPE), including nitrile gloves, lab coats, and respirators, in strict observance of Occupational Safety and Health Administration (OSHA) guidelines and standards for chemicals and pesticides [50, 51].

### Study Area

This study was carried out within the Kimira-Oluch Smallholder Farmers Improvement Project (KOSFIP) site. KOSFIP is an irrigation project located in Rachuonyo (Kimira site) and Homa Bay (Oluch site) sub-counties of Homa Bay County in Kenya. KOSFIP lies between latitudes 0° 20’ S and 0° 30’ S and longitudes 34° 30’ E and 34° 39’ E with an altitude of 1154 m above sea level along the shores of Lake Victoria. The agro-ecological characteristics are sub-humid, with mean annual rainfall of between 740 and 1200 mm and with short and long rainy seasons during April-May and November-December, respectively. The area has mean annual maximum temperatures of 31^0^C and minimum of 18^0^C [24]. The relative humidity is high range between 60 and 75% with potential evapotranspiration rate at 1800 mm and 2000 mm per annum.

### Research Design

#### Experimental Design and Treatments

A single experimental field was set up as a split-plot design in randomized complete block (SP-RCBD). The arrangement had three biological replicates (Figure 2) on a 100 m long by 40 m plot, following OECD guidelines for crop field trials [52]. Commercial seeds of *kale* (Collards Mfalme F1) were purchased from East African Seed Company Limited (Homabay, Kenya). The seeds were planted in a nursery for development before transplanting into the experimental plots.

**Figure 2:**
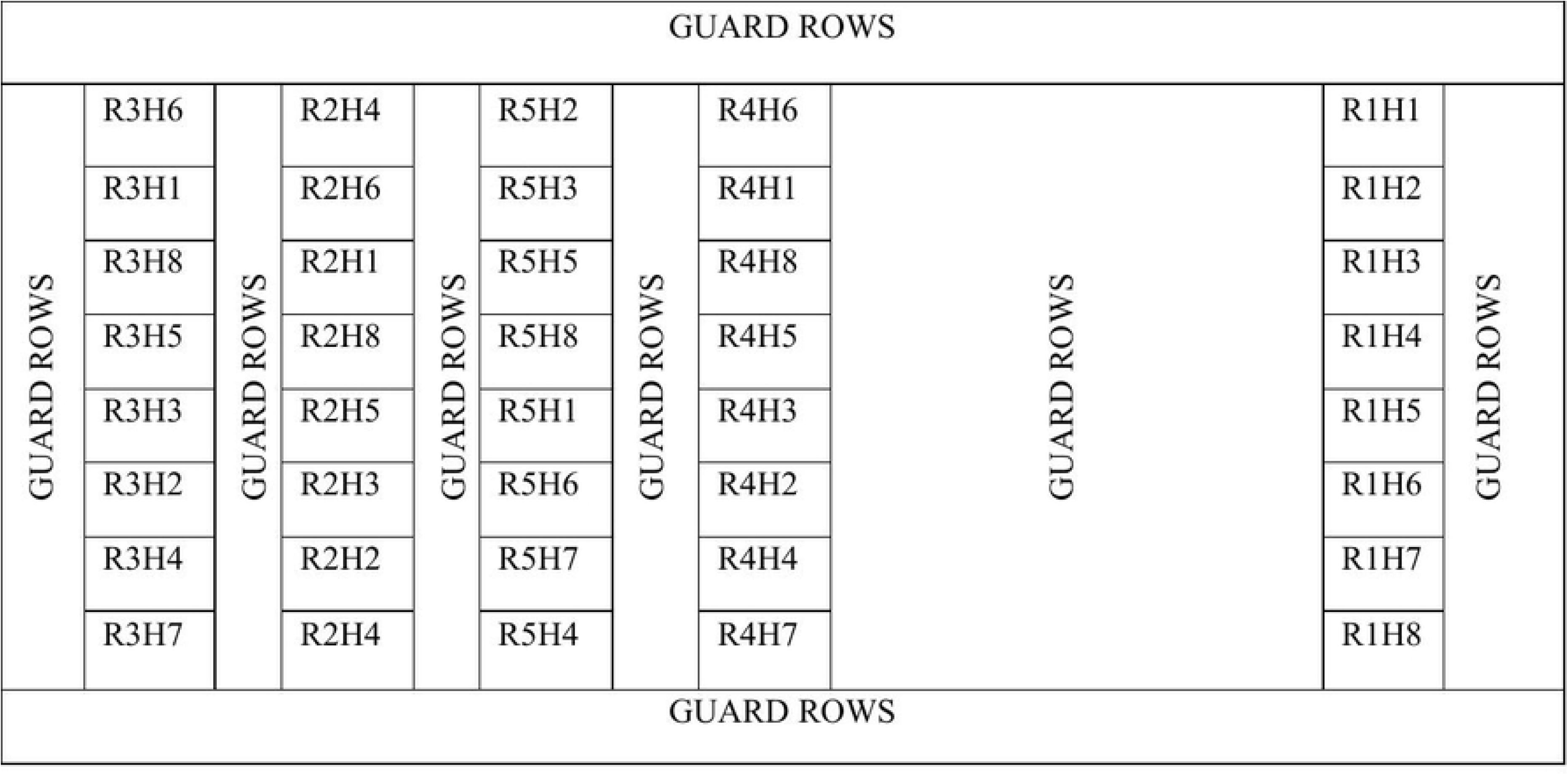
Experimental field lay-out for one replicate of the split-

The main plots consisted of five diazinon application rates: 0.00 L/ha (negative control), 0.6125 L/ha (half-rate), 1.25 L/ha (recommended rate), 1.8625 L/ha (1.5 of recommended rate), and 2.5 L/ha (double rate). Sub-plots consisted of eight harvesting intervals at 0, 5, 10, 13, 16, 18, 20 and 21 days post application. The main treatment plots had 160 plants in 32 rows and five (5) columns. Between every two successive main plots was a guard row of about 5 m wide with pre-planted maize plants of approximately 1.0 m high at the time of treatment. The negative control sub-plot was separated from the rest of the treatments by about 160 m, with an additional larger guard row of maize plants to minimize drift contamination. The Knapsack Sprayer (Farmate model - 17 liters) was calibrated using stationery method [53] modified for applicator walking speed of 1.2 m/s at 144 runs/ha, sprayer pressure and flood-jet nozzle orifice size of 015-F110 for 120 ±5 litres/ha with swath width of 100 cm. The nozzle was maintained at 0.6±0.05 m above the ground to minimize drift. The calibration was set to evenly spread diazinon insecticide on the leaves. At the end of the seventh week (50 days) after transplanting *kale* seedlings, the pesticide Diazol 60EC was sprayed using the calibrated Knapsack sprayer.

#### Collection and Processing of Samples

Composite *kale* leaf samples (1 kg) were collected from each experimental plot [54] using single-use disposable gloves. Dust was removed with a soft brush without washing. To minimize cross-contamination and degradation, samples were packed separately into sterile plastic zip-lock bags, stored in ice-packed cooler bags at about -4^0^C and transported to the laboratory for further preparations and extraction within 24 hours.

The samples were processed using the Quick Easy Cheap Effective Rugged and Safe (QuEChERS) multi-residue method [55], adopted and validated by the Analytical Chemistry Laboratories (ACL) of Kenya Plant Health Inspectorate Services (KEPHIS) as method M0326. Since *kale* is a high-moisture, low-lipid, and low-chlorophyll matrix, M0326 was optimized by omitting the dispersive solid-phase extraction (dSPE) clean-up step. This modification streamlines the analytical workflow, reduces costs, and effectively mitigates matrix-induced false-positive instrument responses without compromising analytical accuracy. This choice aligned with recent methodological advancements for multi-pesticide residue analysis in complex plant tissues [56].

The M0326 procedure began with chopping and homogenizing the samples. Accurately weighed 10.0 ± 0.1 g of the homogenous wet samples and control samples were placed into 50 mL centrifuge tubes. Using an automatic pipette, 50 µL of procedural internal standards (dimethoate D6 (10 ppm) and malathion D10, 10 ppm) and 10.0 ± 0.2 mL of HPLC grade acetonitrile (MeCN) were added. Liquid-liquid partitioning was induced by adding 6.5 g of premixed extraction salts (4.0 ± 0.2 g anhydrous magnesium sulfate, 1.0 ± 0.05 g of sodium chloride, 1.0 ± 0.05 g trisodium citrate dihydrate and 0.5 ± 0.03 g disodium hydrogen citrate sesquihydrate). The tube was closed and shaken by hand to avoid caking, followed by another 1-minute Geno grinder cycle, and centrifuged for 5 minutes at 3700 rpm. An aliquot of 500 µL of the supernatant was transferred into a 2.0 mL vial, diluted with 495 µL of HPLC grade water and 5 µL of injection internal standard (dimethoate D6, 10 ppm). The mixture was finally vortexed to mix for LC-MS/MS analysis.

#### Instrumentation and Method Validation

The extracts were subjected to qualitative and quantitative analysis using an Agilent 6430 LC-ESI-MS/MS system operating in dynamic multiple reaction monitoring (dMRM) mode. Qualitative analysis confirmed analyte identity via precursor-to-product ion transitions and retention time matching. Quantitative analysis determined exact concentrations using matrix-matched calibration curves to account for potential ion suppression or enhancement effects inherent in the complex *kale* matrix [57].

The preparation of calibration solutions was done using a control matrix with below detectable levels (BDLs) of diazinon analytes. Using an automatic pipette, 4 mL of control blank was put into a 15 mL centrifuge tube, followed by 4 mL of HPLC grade water and vortexed to mix. Reference standard solutions of diazinon pesticide were prepared for analysis at concentrations (µg/mL) of 0.005, 0.01, 0.02, 0.05, 0.075, 0.1 and 0.2 for validation of the method, and 0.005 0.02, 0.05, and 0.2 for routine analysis using the blank control.

The binary solvent gradient, precursor and product ions, and retention times were optimised as outlined in the KEPHIS validated method (M0326). The elution system timetable engaged a binary gradient elution with HPLC grade water (A) and HPLC grade acetonitrile (B) as the mobile phase at a column temperature of 40.0 °C (Table 1). The auto-sampler injection and ejection speeds were set at 200µL/min with an injection volume of 3.00µL. The optimized conditions yielded a retention time of 7.8 minutes for diazinon molecule.

**Table 1:** The optimized elution gradient parameters for LC-ESI-MS/MS analysis of diazinon

| Step | Time (min) | Binary Pump Parameters (%) |  |
|---|---|---|---|
| 1 | 2.00 | A; 95.00 | B:5.00 |
| 2 | 5.00 | A:50.00 | B: 50.00 |
| 3 | 11.00 | A:5.00 | B: 95.00 |

Notes: A: HPLC grade water (polar); B: HPLC grade acetonitrile (non-polar)

Standard validation parameters of the QuEChERS Multi-Residue Method for Analysis of Pesticides Residues [55] and LC-ESI-MS/MS separation and determination in high water matrices were used [58]. This included repeatability, linearity, accuracy of recovery, method’s limits of detection and quantitation. Calibration curve (Figure 3) was drawn according to analyte ranges of concentration and responses to the LC-ESI-MS/MS. This was achieved by using five replicates of different concentrations diluted with blank extract samples. Evaluations of accuracy and precision parameters were done by recovery experiments (recovery range of 93 – 123%) in which each analyte standard was spiked with blank *kale* slurry repeated six times. The repeat analytes were prepared separately at three different concentrations of 10, 20, and 50 μg Kg^-1^. Limits of detection (LOD) of each analyte were calculated using the mathematical expression [59]:

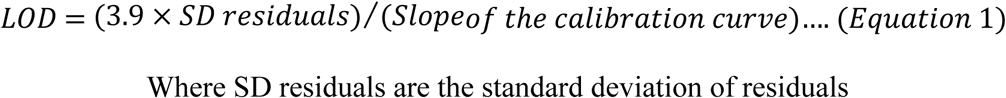

**Figure 3:**
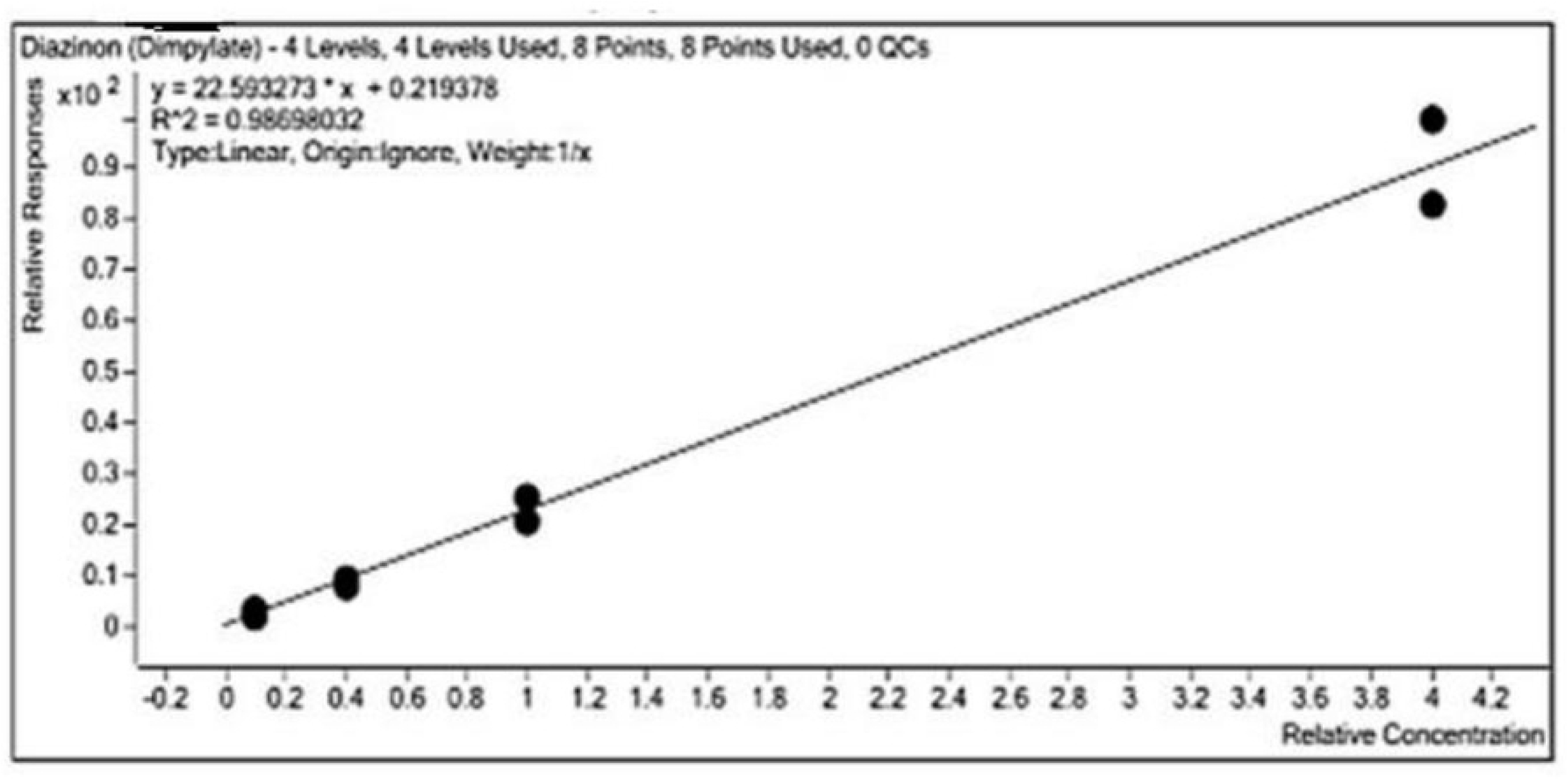
The calibration curve for diazinon molecule showing lin

Where SD residuals are the standard deviation of residuals

The LOD was then validated by comparing the signal-to-noise (S/N) ratio magnitude to the background noise obtained from blank sample in the six replicates that presented mean coefficient of variations (CV) of less than 20%. Similarly, the limits of quantification (LOQs) were calculated using the mathematical expression [59]:

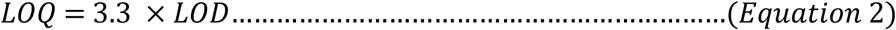

Qualitative and quantitative analysis of the analytes was done using LC – ESI-MS/MS system. The LC-ESI performed chromatographic separation and ionization of analyte molecules. Fragmentation and subsequent detection were achieved using the MS/MS component [58]. A three (3) µL of the solvent, matrix control, calibration standards and spikes, and samples were injected into the LC-MS/MS instrument. Responses were recorded for both internal standards and samples. A calibration curve of responses against concentration of calibration standards was obtained. The results of concentrations of residues of diazinon for all the samples were calculated from responses obtained from the calibration curve. Respective chromatograms and graphics for quantitation and confirmation were obtained.

### Statistical Analysis

Data on the residual levels obtained from LC-MS/MS chromatograms were subjected to statistical analysis of variance (ANOVA) using split plot design in Statistical Analysis Systems’ (SAS) package and the least significant differences (LSDs) were used at p*≤*0.05.

## Results and Discussion

### Results

#### Effect of Post Application Duration on the Residual Levels at the Recommended Rate

Analysis of residual levels for the recommended rate of 1.25 L/ha showed that concentration and relative persistence declined significantly (p*≤*0.05) with increasing post-application periods (Table 2).

**Table 2:** Influence of post application period on residual concentration and relative persistence (%) of diazinon for recommended rate of application (1.25 Litres ha^-1^)

| Post Application Period<br>(Days) | Residual diazinon concentration<br>(mg/kg) | Relative persistence<br>(%) |
|---|---|---|
| 0 | 4.67 | 100.00 |
| 5 | 0.81 | 3.54 |
| 10 | 0.14 | 1.82 |
| 13 | 0.05 | 1.39 |
| 16 | 0.02 | 0.20 |
| 18 | 0.01 | 0.09 |
| 20 | <LOD | 0.00 |
| 21 | <LOD | 0.00 |
| CV (%) | 4.72 |  |
| LSD, (p ≤ 0.05) | 0.04 |  |

The residual levels were modeled using the standard first-order dissipation kinetic equation [33], which assumes exponential decay proportional to the remaining concentration:

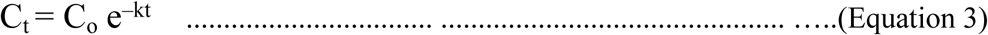

Where,

**C_t_** is the diazinon residual concentration at a post application time in days

**C_o_** is the diazinon residual concentration at a post application period zero days

**ḱ** is the dissipation constant for the rate of application

The recommended PHI of diazinon at the recommended rate of application on *kale* is 12 days with a tolerable maximum residue limit (MRL) of 0.05 mg/kg [17]. However, the MRL was attained on the 13^th^ day post-application. The computation of acceptable Action PHI considers rounding off the concentration to the nearest whole day and adding a 1-day safety margin to ensure residual levels consistently remain below the Codex MRL [60, 61]. This is a standard mathematical practice considered in recent leafy vegetables risk assessments and kinetics modeling [57, 60] to establish the effective action PHI (APHI). Consequently, the APHI for the recommended rate of application was 14 days at KOSFIP.

#### Influence of Rate of Application on Dissipation and Residual Levels

The residual levels of diazinon varied significantly (p ≤ 0.05) with the rates of application (Table 3).

**Table 3:** Diazinon residue levels (mg/Kg) in *kale* for application rates and post application periods.

| PAP | Rates of Diazinon Application (Liters/Ha) |  |  |  |  | Mean PAP |
|  | 0.0000 | 0.61 | 1.25 | 1.86 | 2.50 |  |
|---|---|---|---|---|---|---|
| 0 | < LOD | 2.5523 | 7.987 | 10.4409 | 14.141 | 8.7803 |
| 5 | < LOD | 0.1082 | 0.2826 | 0.5450 | 0.9028 | 0.4597 |
| 10 | < LOD | 0.0739 | 0.1432 | 0.3614 | 0.7137 | 0.3231 |
| 13 | < LOD | 0.0301 | 0.1106 | 0.1636 | 0.3369 | 0.1603 |
| 16 | < LOD | 0.0100 | 0.0158 | 0.0557 | 0.2282 | 0.0770 |
| 18 | < LOD | < LOD | 0.0100 | 0.0330 | 0.1309 | 0.0427 |
| 20 | < LOD | < LOD | < LOD | 0.0187 | 0.0996 | 0.0296 |
| 21 | < LOD | < LOD | < LOD | 0.0155 | 0.0730 | 0.0221 |
| Mean Rate | < LOD | 0.3466 | 1.0683 | 1.4542 | 2.0783 |  |
| CV (%) |  |  | 4.72 |  |  | 4.72 |
| LSD, (p ≤ 0.05) |  |  | 0.0379 |  |  | 0.0585 |

PAP – Post-Application Period (days)

At the recommended PHI (12 days), each successive rate had higher (p ≤ 0.05) levels of diazinon than the previous one. The successive residual concentrations yielded exponential graphs based on *Equation 1* from which computations of residual concentrations at t = 12 days (PHI) were obtained (Table 4). At the recommended PHI, *kale* treated with half-rate (0.6125 litres/ha) had residual levels below the MRL. On the contrary, kale treated with diazinon rates ≥ 1.25 L/ha reported residual levels above the MRL at PHI.

**Table 4:**
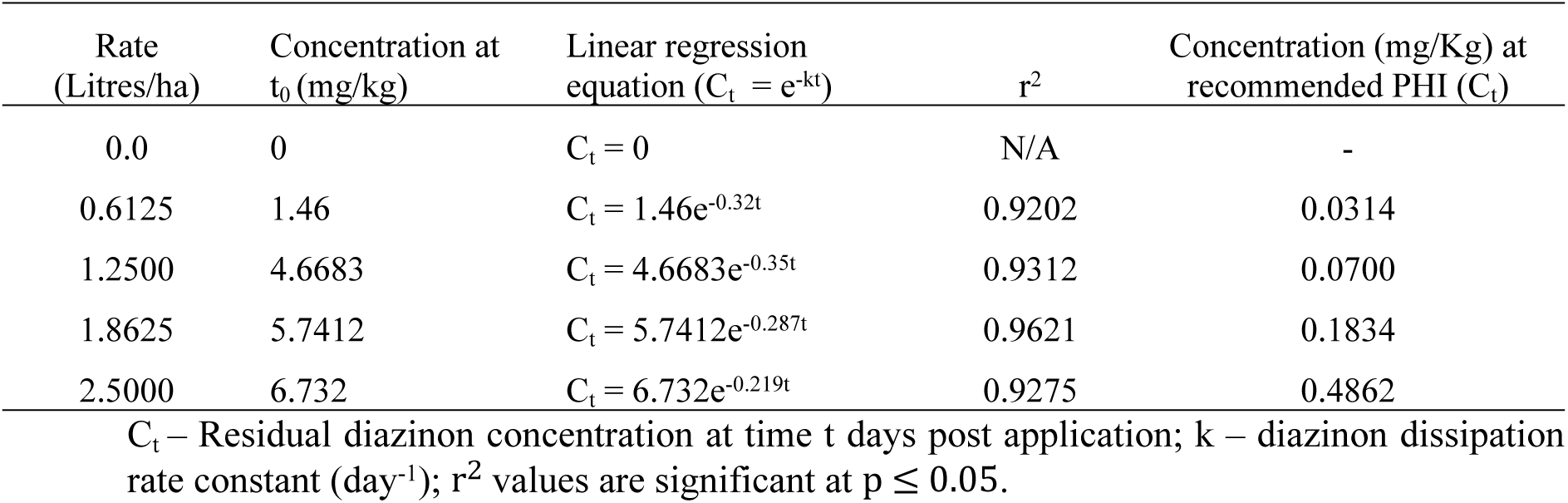
Influence of rate of diazinon application on residual concentrations at PHI on *Kale* of KOSFIP

| Rate (Litres/ha) | Concentration at t<sub>0</sub> (mg/kg) | Linear regression equation (C<sub>t</sub> = e<sup>-kt</sup>) | r<sup>2</sup> | Concentration (mg/Kg) at recommended PHI (C<sub>t</sub>) |
|---|---|---|---|---|
| 0.0 | 0 | C<sub>t</sub> = 0 | N/A | - |
| 0.6125 | 1.46 | C<sub>t</sub> = 1.46e<sup>-0.32t</sup> | 0.9202 | 0.0314 |
| 1.2500 | 4.6683 | C<sub>t</sub> = 4.6683e<sup>-0.35t</sup> | 0.9312 | 0.0700 |
| 1.8625 | 5.7412 | C<sub>t</sub> = 5.7412e<sup>-0.287t</sup> | 0.9621 | 0.1834 |
| 2.5000 | 6.732 | C<sub>t</sub> = 6.732e<sup>-0.219t</sup> | 0.9275 | 0.4862 |

C<sub>t</sub> – Residual diazinon concentration at time t days post application; k – diazinon dissipation rate constant (day<sup>-1</sup>); r<sup>2</sup> values are significant at p ≤ 0.05.

The Action Pre-Harvest Intervals (APHI_0.05_) for each rate of application at which the MRL (0.05 mg/kg) was achieved to the nearest whole number of days were calculated using the safety-margin 1-day method [57, 60]. The rate of dissipation (k^-day^), which displays dissipation efficiency for each rate of application, was consistently declining, implying decreasing efficiency with increasing rates of application (Table 5).

**Table 5:** Dissipation rates and resultant suggested action pre-harvest intervals

| Rate (Litres/ha) | Linear regression equation | *K day<sup>-1</sup>* | RL<sub>50</sub> (days) | MRL achieved at (PAP) days | Suggested APHI<sub>0.05</sub> (days) |
|---|---|---|---|---|---|
| 0.00 | C<sub>t</sub> = 0 | N/A | N/A | - | **-** |
| 0.6125 | C<sub>t</sub> = 1.46e<sup>-0.32t</sup> | 0.320 | 2.17 | 10.55 | **12** |
| 1.2500 | C<sub>t</sub> = 4.6683 e<sup>-0.35t</sup> | 0.350 | 1.98 | 12.96 | **14** |
| 1.8625 | C<sub>t</sub> = 5.7412e<sup>-0.287t</sup> | 0.287 | 2.42 | 16.53 | **18** |
| 2.5000 | C<sub>t</sub> = 6.732e<sup>-0.219t</sup> | 0.219 | 3.16 | 22.39 | **23** |

Notes:
C<sub>t</sub> : Residual diazinon concentration at time *t* days post application. k: diazinon dissipation rate constant (day<sup>-1</sup>), calculated from the negative slope of the linearized first-order kinetic equation- ln (C<sub>t</sub>) = ln (C<sub>0</sub>) −kt. MRL: Maximum Residue Limit; PAP :Post Application Period; PHI: Pre-harvest Interval; RL<sub>50</sub>: Residual half-life is the time it takes for the concentration to drop to 50% of *C*<sub>0</sub>, was calculated as ln (2)/k; APHI – Action Pre-Harvest Interval, is the rounded-up post-application days required to reach the MRL.

The RL_50_ values for the successive rates of application were also established. The RL_50_ of 2.42 days for the rate of application, 1.8625 litres/ha on *kale* at KOSFIP was recorded. At the double recommended rate of application (2.5 litres/ha), an RL_50_ of 3.16 days was reported. The computed post-application period at which the residual diazinon levels would match the recommended Codex MRL was 22.39 days, equivalent to an APHI_0.05_ of 23 days.

## Discussions

### Post-application Duration, Dissipation Dynamics and Matrix Interactions

The levels of diazinon declined significantly across post-application periods. Being a non-systemic endolytic insecticide, diazinon dissipated rapidly between day zero (0) and day five (5) after application. This rapid initial decline could be attributed to its high vapour pressure (9.1 x 10^-5^ mmHg) and resultant high volatility of the molecule [37, 62, 63]. Persistence between five (5) days and 21 days were comparatively lower than day day zero to five. This could be attributed to slow chemical and microbial metabolism within the plant cuticle. The specific biochemical composition, cuticular wax structure, and secondary metabolite profile of *Brassica* species are known to heavily influence the retention, partitioning and degradation kinetics of lipophilic agrochemicals [64]. The results align with earlier findings for diazinon [65] and other organophosphate insecticides on tomatoes [66], olives and olive oil [30, 67], turf grass[67], peach fruit[68], gerbera [69] and varieties of specialty vegetables [70]. Differences in the persistence were observed with diazinon presenting higher residual levels than other organophosphates on different vegetables. This observation could be due to differences in plant leaf characteristics. *Kale* has broad leaves which may hasten rapid initial dissipation but equally retain the pesticide in its cuticles.

### Evaluation of Pre-Harvest Intervals and Action PHI (APHI_0.05_)

The results compared favorably with other studies undertaken to validate diazinon PHI in various vegetables [42, 71]. The concentrations of residual diazinon were 2.066 mg/kg, 2.765 mg/kg and 2.228 mg/kg in eggplant, yardlong bean and brinjal, respectively, at day zero. The levels by the fifth day were 0.729 mg/kg, 0.506 mg/kg and 0.396 mg/kg, respectively. Significant variations in magnitude were observed in residual levels on *kale* for similar days post-application but the trend was similar. The levels for the current study were, however, lower than the findings by Okworo (72), who reported 49.02 ±0.26 mg/kg on day zero. The corresponding APHI_0.05_ for the recommended rate (1.25 L/ha) was 14 days. The APHI_0.05_ established corresponded to earlier recommendations [72, 73]. Given that the recommended rate of application met the optimum conditions for efficacy on target pest and minimum pest resistance to diazinon, the use of diazinon on *kale* within the KOSFIP area of Kenya may be continued with a revised PHI from 12 days to 14 days. Alternatively, the recommended rate of application should be reviewed to the half-rate (0.6125 L/ha).

### Impact of Application Rates on Food Safety and Environmental Sustainability

The findings of Ripley, Ritcey (70) and Willis and McDowell (74), though comparable to the results for rate of 0.6125 litres/ha, indicated that site and consequent environmental variations influenced dissipation rates. At KOSFIP area, for a rate of 0.6125 litres/ha, the Codex MRL was achieved at 10.55 days (approximated to 11 days) which fitted the 12-days PHI. While the suggested PHI for the half rate of application matches the label -recommended application conditions for a rate of 1.25 L/ha, low pest efficacy and subsequent impact on the environment may result from this rate of application.

The resultant RL_50_ values were within the standard RL_50_ values for diazinon in plant matrices [75]. To attain the Codex MRL in *kale* at 1.8625 L/ha, a post-application period of 16.53 days was required. Consequently, an APHI_0.05_ of 18 days was most appropriate for this rate of application. At the double recommended rate of application, 2.5 L/ha, an R_50_ of 3.16 days was reported, which closely corresponded to the mean RL_50_ of 3.25 days in *Poa pratensis L.* [76] and a mean of 3.1 days in Turfgrass [77]. This 3.16 days’ value was higher than the mean RL_50_ of diazinon in plant matrices but was within the acceptable range of 0.8 – 5.2 days in plant matrices [75]. Given that the two plant species reporting dissipation half-lives of 3.25 and 3.1 days were grasses that are treated with higher rates of diazinon, the findings strongly point to a conclusion that regardless of the plant matrix, higher rates of application require longer PHIs to attain the acceptable MRL.

While the food safety level will have been achieved by the computed APHI_0.05_ of 23 days for the 2.5 L/ha rate, the suggested days may be long enough to enhance pest resistance to diazinon. In addition, the long PHI will neither be environmentally sustainable nor economically viable for the farmers. Similarly, very low rates of application suggest a low concentration of active ingredients that may not meet efficacy standards and may result in pest resistance to diazinon. Consequently, a review of the PHI for the recommended rate may be required to minimize residue levels and corresponding health risks to consumers.

Rates of diazinon application above 1.25 L/ha also resulted in unacceptable residual levels of diazinon at PHI. While rates higher than 1.25 L/ha may be due to deliberate overdose during heavy pest infestation, it may also be indicative of a lack of knowledge on interpreting the application rates as provided by GAPs. Experimental double rate of application, 2.5 L/ha, had the highest diazinon residual levels at PHI. The anticipated long residual period of the broad-spectrum insecticide for rates of application above 1.25 L/ha may enhance pest resistance, immediate acute and chronic health risks to consumers, and increased toxicological effects on the general environment. To mitigate the effect of the use of higher rates of application on the environment, training of farmers on good agricultural practices and surveillance on pesticide use may be required. In addition, when heavy pest infestations may demand higher rates of diazinon application and frequencies, as well as multiple applications of recommended rates, farmers must be trained on most effective integrated pest management (IPM) practices. In addition, regulatory authorities and research institutions should collaborate in the review of pesticide and plant-specific label-application conditions. The review will recommend safe post-application periods through action PHIs.

## Conclusions

Diazinon residual levels in *kale* at KOSFIP decrease with increasing post application periods. This is consistent with research showing that the post -application period defined by label PHI is a significant GAP that safeguards consumers. For different rates of diazinon application, residual levels at the recommended PHI obeyed the proportionality principle [45, 78]. Consequently, increasing rates of application required longer post-application periods to attain the recommended MRL. Rates of 0.6125, 1.25, 1.8625, and 2.5 L/ha required action PHIs of 12, 14, 18, and 23 days, respectively, to realize the Codex MRL of ≤ 0.05 mg/kg. This study proposes a mandatory review of the PHI for the recommended rate to 14 days, alongside possible restrictions on the use of diazinon on *kale* at KOSFIP. Similarly, for long term ecological and economic benefits, a collaborative approach between regulatory organizations and farmers should embrace trainings on good agricultural practices (GAPs), including integrated pest management (IPM) strategies.

## Acknowledgements

The authors thank the technical staff of the KEPHIS Analytical Chemistry Laboratory (Onesmus Mwaniki, Samwel Maiyo, Aeline Kiptum and Edmond Momanyi) for their analytical support. We also appreciate the agronomy and environmental team at KOSFIP (Lillian Cherono and Amos Amenya) for their technical and professional support during the study. Special gratitude is extended to leadership of the smallholder farmers’ Community Based Organization (CBO) for granting us exclusive access to the experimental plots and facilitating farmer participation. Furthermore, we appreciate the Maseno University Chemistry Department and the Western Kenya Union of Seventh-day Adventists for their logistical support. This work is derived from a Master of Science in Chemistry thesis submitted and archived at Maseno University [49]. Finally, we acknowledge the use of Grammarly for language editing and grammar refinement for improved readability of the manuscript. The authors reviewed all AI-generated suggestions and take full responsibility for the scientific content and accuracy of the final manuscript.

## References

1. Oirdi MEl, Yaseen M, Farwa U, Raza MA, Farhan M, Sandhu ZA, et al. Crops and people: the dangers and potential benefits of pesticides. Cogent Food & Agriculture. 2024;10(1):2334096. doi: 10.1080/23311932.2024.2334096.

2. Pandya IY. Pesticides and their applications in agriculture. Asian Journal of Applied Science and Technology. 2018;2(2):894–900.

3. Tudi M, Daniel Ruan H, Wang L, Lyu J, Sadler R, Connell D, et al. Agriculture development, pesticide application and its impact on the environment. International journal of environmental research and public health. 2021;18(3):1112. doi: 10.3390/ijerph18031112.

4. Zhou W, Li M, Achal V. A comprehensive review on environmental and human health impacts of chemical pesticide usage. Emerging Contaminants. 2025;11(1):100410. doi: 10.1016/j.emcon.2024.100410.

5. Rajput S, Sharma R, Kumari A, Kaur R, Sharma G, Arora S, Kaur R. Pesticide residues in various environmental and biological matrices: Distribution, extraction, and analytical procedures. Environment, Development and Sustainability. 2022;24(5):6032–52. doi: 10.1007/s10668-021-01722-4.

6. Modu MA, Kodiya MA, Babangida MU, Kabara AD, Ishaq K, Ngoshe HS, Maiva IM. Examining the pollution risks of agrochemicals and paths to environmental sustainability: a systematic review. Journal of Agricultural Economics, Environment and Social Sciences. 2025;11(1):238–55. doi: 10.56160/jaeess/2025/11/1/020

7. Carrasco CL, Di Piazza G, Dujardin B, Marchese E, Medina Pastor P. European Food Safety Authority: The 2023 European Union report on pesticide residues in food. Efsa Journal. 2025;23(5):e9398. doi: 10.2903/j.efsa.2025.9398.

8. Gelaye Y, Negash B. Residue of pesticides in fruits, vegetables, and their management in Ethiopia. Journal of Chemistry. 2024;2024(1):9948714. doi: 10.1155/2024/9948714.

9. Xiao O, Li M, Chen J, Dai X, Kong Z. A Comprehensive Analysis of the Fates of Pesticide Residues in Edible Agricultural Products during Food Processing. Journal of Agricultural and Food Chemistry. 2025;73(30):18525–44. Epub 20250716. doi: 10.1021/acs.jafc.5c05285. PubMed PMID: 40668950.

10. Dhaliwal MS. Handbook of Vegetable Crops: Kalyani publishers; 2007.

11. Šamec D, Urlić B, Salopek-Sondi B. Kale (Brassica oleracea var. acephala) as a superfood: Review of the scientific evidence behind the statement. Critical Reviews in Food Science and Nutrition. 2019;59(15):2411–22. doi: 10.1080/10408398.2018.1454400.

12. Youdim KA, Joseph JA. A possible emerging role of phytochemicals in improving age-related neurological dysfunctions: a multiplicity of effects. Free Radical Biology and Medicine. 2001;30(6):583–94. doi: 10.1016/S0891-5849(00)00510-4.

13. Parkash C, Thakur N, Kumar S. Cabbage, Brussels Sprouts, and Kale Genetic Resources. Vegetable Crops: Springer; 2025. p. 721–56.

14. Mbogori T, Mucherah W. Nutrition transition in Africa: Consequences and opportunities. Global Journal of Transformative Education. 2019;1(1):5–10. doi: 10.14434/gjte.v1i1.26141.

15. Seif AA, Nyambo B. Integrated Pest Management for Brassica Production in East Africa: A Guidebook. Nairobi, Kenya: ICIPE Science Press; 2013.

16. Bollmohr DS. Highly Hazardous Pesticides Report 2023 (Route to Food Initiative, Issue. 2023.

17. PCPB. List of Registered Products for Use in Kenya. 11th ed. Nairobi, Kenya: Pest Control Products Board; 2018. p. 404.

18. USEPA. United States Environmental Protection Agency: Guidance for the Reregistration of Pesticide Products Containing Diazinon as the Active Ingredient. EPA/540/RS89-016. Washington DC.: National Service Centre for Environmental Publications. Office of Pesticides an d Toxic Substances; 1988.

19. Barrett K, Jaward FM. A review of endosulfan, dichlorvos, diazinon, and diuron– pesticides used in Jamaica. International journal of environmental health research. 2012;22(6):481–99. doi: 10.1080/09603123.2012.667794.

20. Coats J. Pesticide degradation mechanisms and environmental activation. In: Somasundaram L, Coats JR, editors. Pesticide Transformation Products. Washington DC: Entomology, American Chemical Society; 1991. p. 10–33.

21. Kuca K, Jun D, Musilek K. Structural requirements of acetylcholinesterase reactivators. Mini Reviews in Medicinal Chemistry. 2006;6(3):269–77.

22. Richmond M. Cancer Hazards: Parathion, Malathion, Diazanon, Tetrachlorvinphos and Glyphosate: Springer; 2021.

23. USAID, KAVCE. U.S. AID, & Kenya Agricultural Value Chain Enterprises: Pesticide evaluation report and safer use action plan. www.tri.org/sites/default/files/kaves-persuap.pdf. 2014.

24. ADB G. Government of Kenya, & African Development Fund. Agriculture and Rural Development. Kimira-Oluch Smallholder Farmers Improvement Project Appraisal Report. http://www.afdb.org/fileadmin/uploads/afdb/Documents /Project-and-Operations/KE-. 2006.

25. Jaetzold R, Schmidt H, Hornetz B, Shisanya C. Farm Management Handbook of Kenya Vol. II. 2nd ed. Nairobi, Kenya: Continental Graphics; 2009.

26. Cilas C, Goebel F-R, Babin R, Avelino J. Tropical crop pests and diseases in a climate change setting—A few examples. Climate change and agriculture worldwide: Springer; 2015. p. 73-82.

27. Nurhamati D. Climate change, environment and plant diseases development. International Seminar “Exploring Potential Research”; 20–22 October 2011; Palembang, Indonesia. https://www.researchgate.net/publication/313710653 2011.

28. Kiwango AP, Kassim N, Kimanya EM. Pesticide residues in vegetables: practical interventions to minimize the risk of human exposure in Tanzania. Current Journal of Applied Science and Technology. 2018;26(1):1–18.

29. Oromo GO, Owuor PO, Kwach B, Otieno P. Diazinon residues levels in farm-gate Brassica oleracea var. acephala of Kimira-Oluch smallholder farm improvement project, Kenya. PloS one. 2025;20(5):e0310586. doi: 10.1371/journal.pone.0310586

30. Cabras P, Angioni A, Garau VL, Melis M, Pirisi FM, Karim M, Minelli EV. Persistence of insecticide residues in olives and olive oil. Journal of Agricultural and Food Chemistry. 1997;45(6):2244–7. doi: 10.1021/jf960922e.

31. Li Z. Modeling pesticide dissipation half-lives in plants with effects of fertilizer application: a flexible simulation tool. Science of The Total Environment. 2023;893:164739. doi: 10.1016/j.scitotenv.2023.164739.

32. Jacobsen RE, Fantke P, Trapp S. Analysing half-lives for pesticide dissipation in plants. SAR and QSAR in Environmental Research. 2015;26(4):325–42. doi: 10.1080/1062936X.2015.1034772.

33. Fantke P, Juraske R. Variability of pesticide dissipation half-lives in plants. Environmental Science & Technology. 2013;47(8):3548–62. doi: 10.1021/es303525x.

34. Hoagland RE, Zablotowicz R, Hall JC. Pesticide metabolism in plants and microorganisms: an overview. In: Hall JC, Hoagland RE, Zablotowicz RM, editors. Pesticide Biotransformation in Plants and Microorganisms. Washigton DC: American Chemical Society Symposium Series. American Chemical Society; 2001. p. 2–27.

35. Zablotowicz RM, Hoagland RE, Hall JC. Metabolism of pesticides by plants and prokaryotes. In: Clark JM, Ohkawa H, editors. Environmental Fate and Safety Management of Agrochemicals. Washington D.C.: American Chemical Society; 2005. p. 168–84.

36. Zongmao C, Haibin W. Factors affecting residues of pesticides in tea. Pesticide Science. 1988;23(2):109–18. doi: 10.1002/ps.2780230204.

37. Karthika C, Muraleedharan NN. Residual deposits in green tea shoots and black tea after individual and combined application of propiconazole and copper oxychloride. Journal of the Science of Food and Agriculture. 2009;89(11):1851–6. doi: 10.1002/jsfa.3661.

38. Pérez EH, Paez MI, Figueroa A. Effect of humidity and temperature on dissipation of chlorpyrifos and diazinon in andic soils, cauca, Colombia. Asian Journal of Chemistry. 2013;25(16):9208–12. doi: 10.14233/ajchem.2013.15166.

39. Sehgal A, Reddy KR, Walne CH, Barickman TC, Brazel S, Chastain D, Gao W. Climate stressors on growth, yield, and functional biochemistry of two Brassica species, kale and mustard. Life. 2022;12(10):1546. doi: 10.3390/life12101546.

40. Chen C, Qian Y, Chen Q, Tao C, Li C, Li Y. Evaluation of pesticide residues in fruits and vegetables from Xiamen, China. Food Control. 2011;22(7):1114–20. doi: 10.1016/j.foodcont.2011.01.007.

41. Hanson R, Dodoo D, Essumang D, Blay Jr J, Yankson K. The effect of some selected pesticides on the growth and reproduction of fresh water Oreochromis niloticus, Chrysicthys nigrodigitatus and Clarias gariepinus. Bulletin of Environmental Contamination and Toxicology. 2007;79(5):544–7. doi: 10.1007/s00128-007-9279-3.

42. Prodhan MDH, Akon MW, Alam SN. Determination of pre-harvest interval for quinalphos, malathion, diazinon and cypermethrin in major vegetables. J Environ Anal Toxicol. 2018;8(1):553. doi: 10.4172/2161-0525.1000553.

43. Tegekanya R, Wenaty A, Chove B, Mbwana H. Prevalence of Organophosphate Pesticide Residues and the Associated Risks of Dietary Exposure through Selected Vegetables from Ilala District, Dar es Salaam, Tanzania. ASIAN FOOD SCIENCE JOURNAL Учредители: Sciencedomain International. 2025;24(2):52–64. doi: 10.9734/afsj/2025/v24i2772.

44. Uysal-Pala C, Bilisli A. Fate of endosulfan and deltamethrin residues during tomato paste production. Journal of central European agriculture. 2006;7(2):343–8. doi: 10.5513/jcea.v7i2.381.

45. MacLachlan DJ, Hamilton D. A review of the effect of different application rates on pesticide residue levels in supervised residue trials. Pest management science. 2011;67(6):609–15. doi: 10.1002/ps.2158.

46. Sadło S. Quantitative relationship of application rate and pesticide residues in greenhouse tomatoes. Journal of AOAC International. 2000;83(1):214–9. doi: 10.1093/jaoac/83.1.214

47. Maulia R, Ramadhani J, Mansyah B. The impact of pesticide use on residuals in vegetable products in Palangka Raya. Medical Technology and Public Health Journal. 2025;9(1):31–8. doi: 10.33086/mtphj.v9i1.5924.

48. Udimal TB, Peng Z, Cao C, Luo M, Liu Y, Mensah NO. Compliance with pesticides’ use regulations and guidelines among vegetable farmers: Evidence from the field. Cleaner Engineering and Technology. 2022;6:100399. doi: 10.1016/j.clet.2022.100399.

49. Oromo OG. Residual diazinon in Brassica oleracea var. Acephala and influence of application conditions on its levels in Kimra-Oluch Smallholder Farmers Improvement project, Kenya. Maseno University Press: Maseno; 2021.

50. American Chemical Society. Identifying and Evaluating Hazards in Research Laboratories. Guidelines developed by the Hazard Identification and Evaluation Task Force of the American Chemical Society’s Committee on Chemical Safety. Washington DC: American Chemical Society; 2015.

51. Fargnoli M, Lombardi M, Puri D, Casorri L, Masciarelli E, Mandić-Rajčević S, Colosio C. The safe use of pesticides: A risk assessment procedure for the enhancement of Occupational Health and Safety (OHS) management. International Journal of Environmental Research and Public Health. 2019;16(3):310. PubMed PMID: doi10.3390/ijerph16030310.

52. OECD. OECD guideline for the testing of chemicals. The Hershberger. 2001;601:858.

53. Megahed HA, Fouad HA, Rasmy AM, Mousa AM. Improvement of spray distribution pattern for a knapsack sprayer using boom spray nozzles. Al-Azhar Journal of Agricultural Engineering. 2021;1(1):9–18. doi: 10.21608/azeng.2021.209944

54. Baig SA, Akhtera NA, Muhammad Ashfaq MA, Asi MR. Determination of the organophosphorus pesticide in vegetables by high-performance liquid chromatography. American-Euroasian Journal of Agriculture and Environmental Sciences. 2009;6(5):513–9.

55. Anastassiades M, Lehotay SJ, Štajnbaher D, Schenck FJ. Fast and easy multiresidue method employing acetonitrile extraction/partitioning and “dispersive solid-phase extraction” for the determination of pesticide residues in produce. Journal of AOAC International. 2003;86(2):412–31. doi: 10.1093/jaoac/86.2.412.

56. Ruan J, Li G, Wang Y, Li A, Wang J, Niu H, et al. Development of a modified QuEChERS-UPLC-MS/MS method based on multi-walled carbon nanotubes for 27 pesticide residues followed by determination of the residue levels and dietary intake risk assessment in Chrysanthemum morifolium Ramat. Food Chemistry X. 2025;31:103154. Epub 20251011. doi: 10.1016/j.fochx.2025.103154. PubMed PMID: 41140594; PubMed Central PMCID: PMCPMC12552538.

57. Zhang X, Jiang Z, Han L, Wu X. Dissipation kinetics, residue level, and risk assessment of chlorantraniliprole in Rosa roxburghii and its residue removal using household decontamination technique. Quality Assurance and Safety of Crops & Foods. 2024;16(1):108–20.

58. Su Y, Lu J, Li F, Liu J. Establishment of a modified QuEChERS extraction and liquid chromatography-tandem mass spectrometry method for multiple pesticide residues followed by determination of the residue levels and exposure assessment in livestock urine. Journal of Chromatography A. 2024;1714:464547. doi: 10.1016/j.chroma.2023.464547.

59. European Union. Guidance Document on the Estimation of LOD and LOQ for Measurements in the Field of Contaminants in Food and Feed: Publications Office of the European Union; 2016.

60. FAO. Evaluation of pesticide residues for estimation of maximum residue levels and calculation of dietary intake: Training manual Italy: Food and Agriculture Organization of the United Nations.; 2012.

61. Ahmed N, Zhang B, Deng L, Bozdar B, Li J, Chachar S, et al. Advancing horizons in vegetable cultivation: a journey from ageold practices to high-tech greenhouse cultivation—a review. Frontiers in Plant Science. 2024;15:1357153. doi: 10.3389/fpls.2024.1357153.

62. Fenoll J, Hellín P, Camacho MdM, López J, González A, Lacasa A, Flores P. Dissipation rates of procymidone and azoxystrobin in greenhouse grown lettuce and under cold storage conditions. International Journal of Environmental and Analytical Chemistry. 2008;88(10):737–46. doi: 10.1080/03067310801975118.

63. Fenoll J, Hellín P, López J, González A, Lacasa A, Flores P. Dissipation rates of fenitrothion in greenhouse grown lettuce and under cold storage conditions. International Journal of Food Science and Technology. 2009;44(5):1034–40. doi: 10.1111/j.1365-2621.2008.01874.x.

64. Tascone O, Fillâtre Y, Roy C, Meierhenrich UJ. Behavior of Multiclass Pesticide Residue Concentrations during the Transformation from Rose Petals to Rose Absolute. Journal of Agricultural and Food Chemistry. 2015;63(20):4922–32. Epub 20150519. doi: 10.1021/acs.jafc.5b00985. PubMed PMID: 25942486.

65. Poisot A-S, Casey S. Report of the FAO Internal Workshop on Good Agricultural Practices, Rome, Italy, 27-29 October 2004. FAO GAP Working Papers Series (FAO); Rome (Italy), 27–29 Oct 2004: Food and Agriculture Organization; 2007.

66. Prieto A, Molero D, González G, Buscema I, Ettiene G, Medina D. Persistence of methamidophos, diazinon, and malathion in tomatoes. Bulletin of Environmental Contamination & Toxicology. 2002;69(4):479–85. doi: 10.1007/s00128-002-0087-5.

67. Kuhr RJ, Tashiro H. Distribution and persistence of chloropyrifos and diazinon applied to turf. Bulletin of Environmental Contamination and Toxicology. 1978;20(1):652–6. doi: 10.1007/BF01683579.

68. Minelli EV, Angioni A, Cabras P, Garau VL, Melis M, Pirisi FM, et al. Persistence of some pesticides in peach fruit. Journal of Food Science. 1996;8(1):57–62.

69. Hatzilazarou SP, Charizopoulos E, Papadopoulou-Mourkidou E, Economou AS. Persistence of chlorpyrifos, diazinon and dimethoate sprayed in the greenhouse environment during hydroponic cultivation of Gerbera. Agronomy for sustainable development. 2005;25(2):193–9. doi: 10.1051/agro:2005020.

70. Ripley BD, Ritcey GM, Harris CR, Denommé MA, Lissemore LI. Comparative persistence of pesticides on selected cultivars of specialty vegetables. Journal of Agricultural and Food Chemistry. 2003;51(5):1328–35. doi: 10.1021/jf020139o.

71. Kabir KH, Rahman MA, Ahmed MS, Prodhan MDH, Akon MW. Determination of residue of diazinon and carbosulfan in brinjal and quinalphos in yard long bean under supervised field trial. Bangladesh Journal of Agricultural Research. 2008;33(3):503–13. doi: 10.3329/bjar.v33i3.1609.

72. Okworo EK. Assessment of the Fate of Selected Pesticides on Vegetables in Naivasha Area: University of Nairobi]. http://hdl.handle.net/1129/102919; 2017.

73. FAO/WHO, editor 1993 FAO/WHO Joint Meeting on Pesticide Residues (JMPR) Report evaluated the safety and maximum residue limits of agricultural chemicals in food.1993 20–29 September 1993; Geneva, Switzerland.

74. Willis GH, McDowell LL. Pesticide persistence on foliage. In: Ware GW, editor. Reviews of Environmental Contamination and Toxicology: Continuation of Residue Reviews. 100. New York, NY: Springer; 1987. p. 23–73.

75. Lewis KA, Tzilivakis J, Warner DJ, Green A. An international database for pesticide risk assessments and management. Human and Ecological Risk Assessment: An International Journal. 2016;22(4):1050–64. doi: 10.1080/10807039.2015.1133242.

76. Sears MK, Chapman RA. Persistence and movement of four insecticides applied to turfgrass. Journal of Economic Entomology. 1979;72(2):272–4. doi: 10.1093/jee/72.2.272.

77. Lemmon CR, Pylypiw HM. Degradation of diazinon, chlorpyrifos, isofenphos, and pendimethalin in grass and compost. Bulletin of Environmental Contamination and Toxicology. 1992;48(3):409–15. doi: 10.1007/BF00195640.

78. Sadlo S. Quantitative relationship of application rates and pesticide residues in greenhouse tomatoes. Jurnal of AOAC International. 2000;83(1):214–9. doi: 10.1093/jaoac/83.1.214.

